# Integration of chemical structure and cellular morphology into machine learning models for virtual screening

**DOI:** 10.64898/2026.11.26.769553

**Authors:** Vanessa Smer-Barreto, Richard J. R. Elliott, John C. Dawson, Neil O. Carragher, Diego A. Oyarzún

## Abstract

Cell Painting (CP) is a widely adopted technology for studying cellular responses to chemical perturbations that support early drug stage drug discovery campaigns. Here, we present a strategy for integrating CP data with chemical structure into predictive machine learning models of compound activity that are suitable for virtual screening campaigns. The approach combines clustering on CP space, which labels compounds according to their phenotypic endpoints, with supervised classification models trained on chemical structure data. We demonstrate the strategy using CP data from glioblastoma multiforme (GBM), a brain tumour for which no new drug candidates have been approved in over two decades. We clustered and labelled compounds from the LOPAC-1280 library screened on a mesenchymal patient-derived GBM stem cell line. The phenotypic labels showed good agreement with known compound annotations and captured information encoded in the phenotypic space that could not be extracted from chemical structure alone. We used these labels to train binary classification models using physicochemical descriptors as features. The models were validated against an independent CP screen of a highly selective chemical probe library of compounds on the same cell line, and they showed a promising ability to stratify compounds by predicted activity. Our approach can be readily adapted to a range of disease-specific CP datasets, enabling drug screening teams to extend their workflows with predictive machine learning models trained on their existing data.

**Graphical abstract.**
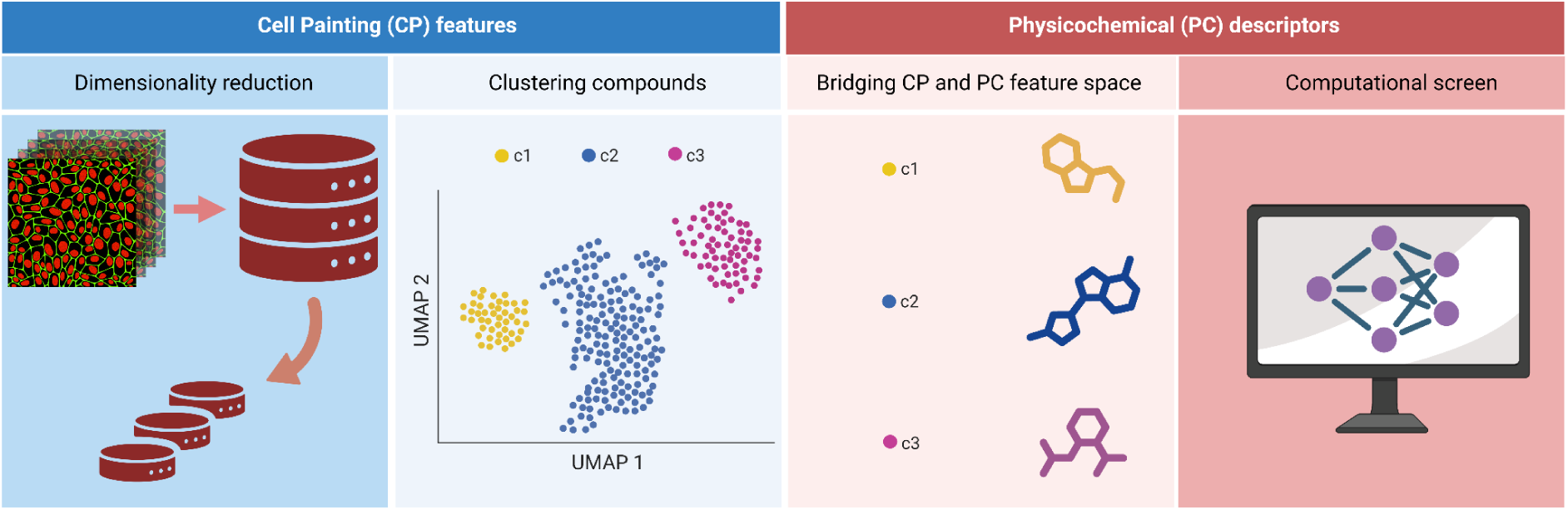
From phenotypic screen to virtual screening. Cell Painting morphological profiling enables machine learning-guided molecular property prediction. Created in BioRender.

## 1 Introduction

High-throughput imaging is an established methodology for analysing the effects of experimental chemical or genetic perturbation screens on cellular models at scale^1^. Cell Painting (CP) is a popular technique for image-based profiling that uses fluorescent dyes to label distinct cellular components, from which thousands of morphological features can be extracted^2,3^. The Cell Painting assay, originally established by the Broad Institute^4^, multiplexes several fluorescent dyes imaged in different spectral channels. The assay is readily compatible with automated high-content imaging platforms and high-throughput chemical or genetic perturbation screens in established cell line models. For oncology applications, Cell Painting can uncover disease relevant phenotypes that are not revealed by traditional univariate cell viability or nuclei count assays such as DNA damage, senescence, polarization, mitochondrial and endoplasmic reticulum stress and mitotic or cytokinesis defects. High-throughput Cell Painting feature screens offer extensive capabilities to understand compound mechanism of action^5,6^ and triage undesired mechanism-of-action from further drug discovery investment or reveal novel and desired ones. As a result, Cell Painting is often employed in phenotypic drug discovery campaigns^7^, which have gained increasing interest due to high attrition rates of conventional target-orientated discovery, and the increased focus on diseases that are polygenic, lack specific targets, or involve undruggable targets^8^.

The analysis of CP data relies increasingly on tools from machine learning for data processing tasks such as morphological profiling^9,10^, feature selection^11^, and batch correction^12^. Applications of machine learning have also expanded into predictive modelling for identification of biological activity^13–15^, mechanism of action^16,17^, and cellular phenotypes^18–20^. Deep learning models from computer vision, in particular, can be trained directly on microscopic images, but this requires technical expertise that screening laboratories often lack. As a result, for downstream analyses many laboratories employ software such as CellProfiler^21^ or Pycytominer^22^ that automatically extract thousand of features (e.g. various measures of size, shape, texture, intensity, organelle status and many others) to produce a data-rich cytological profile that is suitable for the detection and classification of cellular phenotypes.

Machine learning models for virtual screening can be powerful tools for early hit identification^23^. These models are typically trained on chemical structures paired with labels from activity assays; as a result, they tend to predict compounds that are structurally similar to those in the training set^24^. One way to address this is to use richer, higher-dimensional readouts of activity, and train models that learn to correlate structure and complex changes in cellular morphology. To explore this idea, we developed a strategy that integrates CP data and structural information into predictive models of compound activity. It combines clustering of Cell Profiler outputs with supervised training on physicochemical descriptors, first using dimensionality reduction to obtain phenotypic clusters, and then using these as phenotypic labels for training classifiers of compound activity. We illustrate the different components of the approach with CP and compound data from two chemical libraries (LOPAC-1280 and the Comprehensive anti-Cancer small-Compound Library^25^, (C3L)) applied to patient-derived cell lines of glioblastoma multiforme (GBM), the most common and aggressive primary brain tumour found in human adults, characterised by substantial heterogeneity^26–28^. GBM is a cancer of unmet need where the standard-of-care treatment of patients has remained unchanged for 20 years. Treatment prolongs the median overall survival of patients from 12 to 15 months^29,30^, and clinical trials with more modern targeted therapies have failed to demonstrate durable responses across heterogeneous patient populations^31^.

We trialled our approach on a CP assay of a mesenchymal patient-derived GBM stem cell line^32^, a subtype with the worst prognosis and with marked therapy resistance^33^. We clustered and labelled 1,276 compounds from the LOPAC-1280 library, distributed across four imaging plates. On each plate, the morphological labels were only weakly reflected in physicochemical descriptors and we found evidence that these labels contain information beyond chemical structure and cell viability. We trained binary classification models using physicochemical descriptors as features and the morphological labelled for supervision. When applied to the C3L library, the trained classifiers models assigned modestly higher scores to cytotoxic compounds, and they ascribed non-negligible scores to compounds that produced large phenotypic change without cytotoxicity. These results suggest that existing high-throughput imaging workflows can be readily combined with structure-based virtual screens to prioritise compounds that alter cell morphology.

## 2 Results

### 2.1 Dimensionality reduction of Cell Painting data for compound clustering

One of the most common applications of Cell Painting (CP) data is for clustering compounds according to their phenotypic end points. However, while CP assays are inherently high-throughput, the thousands of features generated can hinder results interpretation due to curse-of-dimensionality issues and redundancy across correlated features. To extract the most valuable information from these data, we devised a dimensionality reduction routine applied on a per-plate basis, avoiding batch effects that could distort the clustering of compound treatments. To demonstrate our methodology, we used a subset of a GBM phenotypic screening assay^32^ conducted on a patient-derived GBM stem cell line representative of the mesenchymal transcriptomic subtype of disease (GCGR-E21). The Library of Pharmacologically Active Compounds (LOPAC-1280), comprising 1,276 unique compounds after deduplication, was screened on GCGR-E21 cells at four concentrations (3 μM, 300 nM, 30 nM, and 3 nM). The 3 μM plates were selected for this study as they exhibited the strongest separation between positive and negative controls in exploratory data analysis. The 1,276 compounds were distributed across four 384-well plates, each processed with CellProfiler^21^ to obtain 1,154 morphological features per field of view.

After quality filtering and decorrelation (see Methods), the feature space was reduced to approximately 500 features per plate, and projected into a two-dimensional Uniform Manifold Approximation and Projection (UMAP) embedding (Fig. 1A). To further reduce dimensionality while preserving information content, we applied a basis-vector projection using Principal Component Analysis (PCA), selecting features by their magnitude and direction across 12 uniformly distributed sectors of the biplot of the first two PCs (Fig. 1B, Supp. Fig. 1). This approach reduced the feature space to 84 features per plate. To assess whether this reduction preserved the global structure of the data, we re-computed a UMAP embedding of the reduced feature set in PC space with the same hyperparameters for fair comparison (Fig. 1C). The reduced representation qualitatively recovered the overall topology of the positive controls in the dataset, and maintained the wide distribution of the negative controls, suggesting that the 84 retained features capture the dominant sources of phenotypic variation.

**Figure 1.**
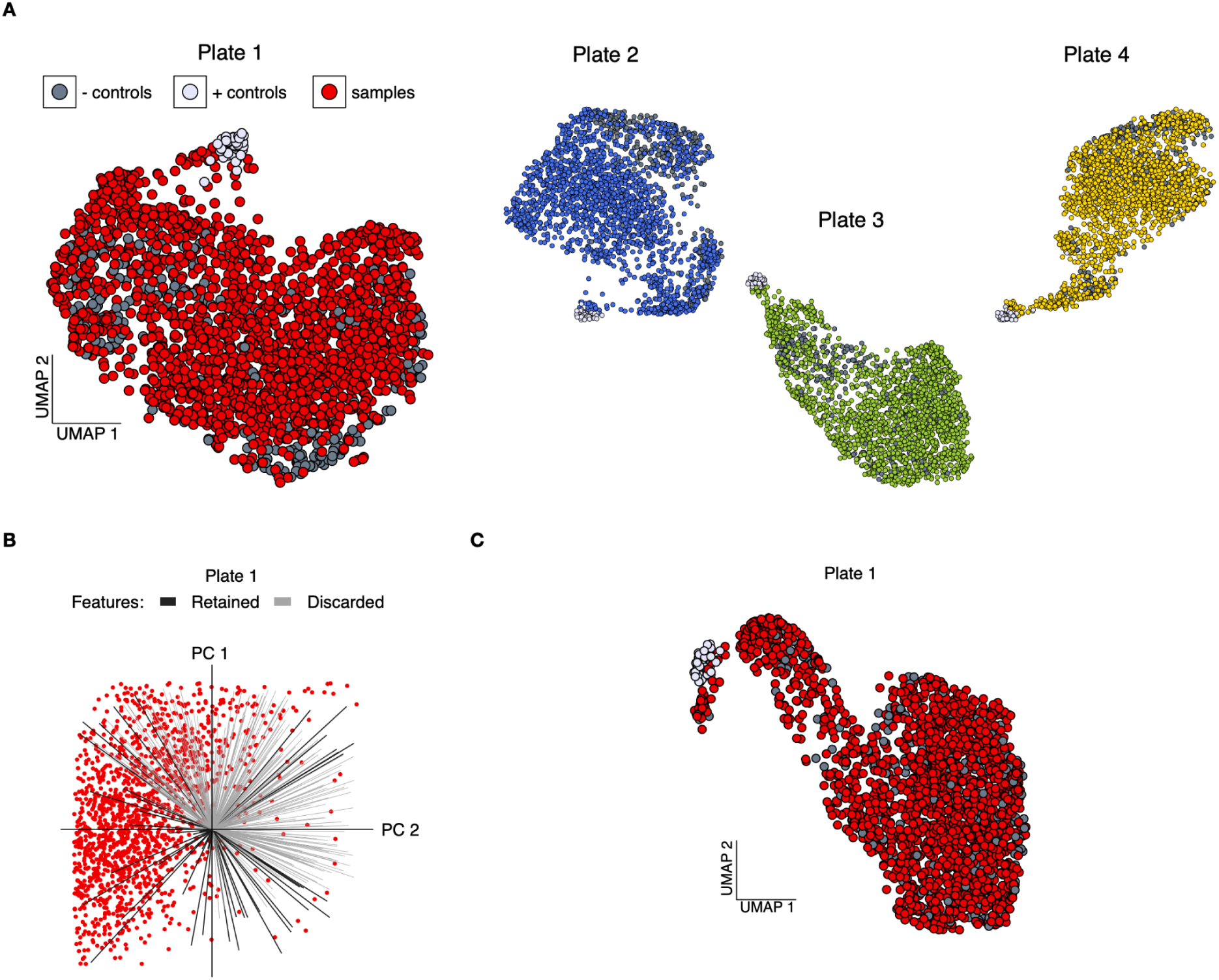
Dimensionality reduction of Cell Painting features. (**A**) Two-dimensional UMAP projection of Cell Painting features from each of the four plates with N=1,276 total compounds from the LOPAC-1280 library applied to the GCGR-E21 GBM mesenchymal cell line. Features were cleaned, and correlated features were removed, prior to projection (see Methods). Each dot corresponds to a single field of view. Compounds were imaged across up to six fields of view per well, yielding up to six dots per compound treatment. Treatments include DMSO negative controls, positive controls, and sample compounds (approximately 500 Cell Painting features and 307 sample compounds per plate; exact figures in Methods). The full library is distributed across four imaging plates. (**B**) Feature selection in Principal Component (PC) space for the compounds in panel A. Each point in the biplot is a sample projected onto PCs 1 and 2. The vector magnitude shows how strongly each original CP variable contributes to the principal components. Longer arrows indicate a stronger influence on PCs 1 and 2. The angles between vectors correspond to correlations between variables, with small angles representing a strong positive correlation. We partitioned the PC biplot into 12 equiangular sectors and retained the top 7 features with largest magnitude per sector. This reduced the feature space to 84 dimensions; biplots for plates 2–4 are shown in Supplementary Figure 1. **(C)** Two-dimensional UMAP projection of Plate 1 in the reduced PC space (84 dimensions); UMAP projections for plates 2-4 are shown in Supplementary Figure 2.

Using the reduced feature space, we performed *k-*means clustering on each LOPAC-1280 library plate individually. We computed the total within-cluster sum of squares across *k* = 2 to *k* = 20, which revealed an elbow at *k* = 6, suggesting that gains in explained variance were minimal beyond this level of clustering across all plates (Fig. 2A). The CP features could thus distinguish six groups of compounds with distinct, but as yet uncharacterised, effects on cell morphology. To validate the approach against known compound annotations, we employed the negative and positive controls as ground truth. We reasoned that *k* = 2 annotations would be insufficient, as it would allow only for a binary partition that aggregates potentially interesting morphologies with the controls. Conversely, the use of *k* = 6, while statistically supported by the elbow analysis (Fig. 2A), would produce clusters that could not be grounded biologically given only two reference annotations. We therefore selected *k* = 3 as an acceptable trade-off: if our clustering strategy successfully captures morphological differences, we would expect the negative and positive control fields of view to segregate into two distinct clusters, with the third cluster capturing sample compounds whose phenotypic profiles resemble neither control.

**Figure 2.**
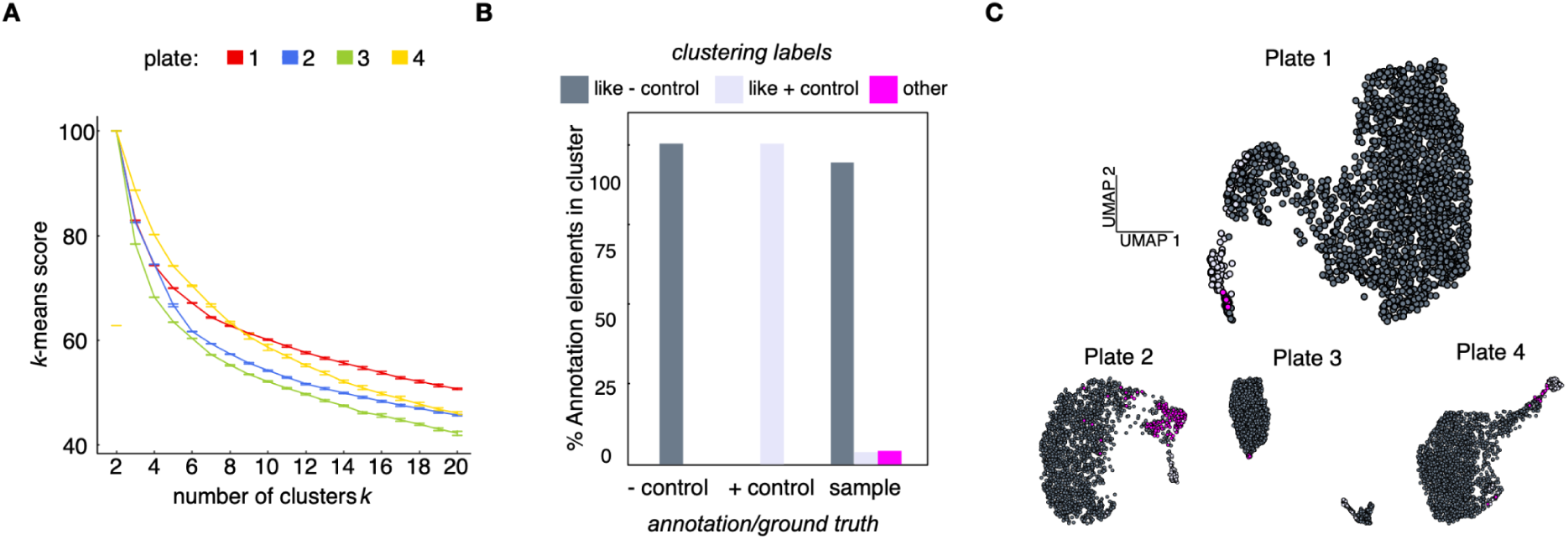
Compound clustering and labelling using Cell Painting features. (**A**) Elbow plot of *k*-means scores (total within-cluster sum of squares) for *k* = 2 to *k =* 20 across the four LOPAC-1280 library plates; the clustering algorithm was initialised with 25 random starting configurations (n_init=25) and a maximum of 10 iterations per run (max_iter=10). (**B**) Distribution of compounds across the *k*-means clusters with *k*=3 (‘like -control’, ‘like + control’, ‘other’), aggregated across all four plates. Bars are grouped by annotation (negative control, positive control, sample) and each bar represents the fraction of compounds assigned to each cluster. Positive and negative controls are predominantly assigned to distinct clusters, supporting the validity of the clustering. (**C**) Two-dimensional UMAP projection of compound treatments from each LOPAC-1280 library plate, constructed using the reduced set of 84 features retained in Fig. 1B and Supp. Fig. 1 depending on the plate number.

We validated this hypothesis by clustering each plate into *k* = 3 groups (‘like + control’, ‘like - control’, and a third cluster with ‘other’ compounds) against three annotations (positive controls, negative controls, and all remaining sample compounds). Examination of cluster membership (Fig. 2B) revealed that both positive and negative controls were consistently assigned to two distinct clusters across all four plates, which we named ‘like + control’ and ‘like - control’, respectively. This demonstrates that the phenotypic signal captured by the CP features correlated with ground truth annotations. The cluster containing negative controls was enriched for sample compounds, which suggests that most compounds do not perturb cellular morphology substantially. A third cluster (labelled as ‘other’) contained a small number of sample compounds, which suggests the approach has promising selectivity for hit prioritisation. The label assignments for each compound per plate are shown in Table 1.

**Table 1:**
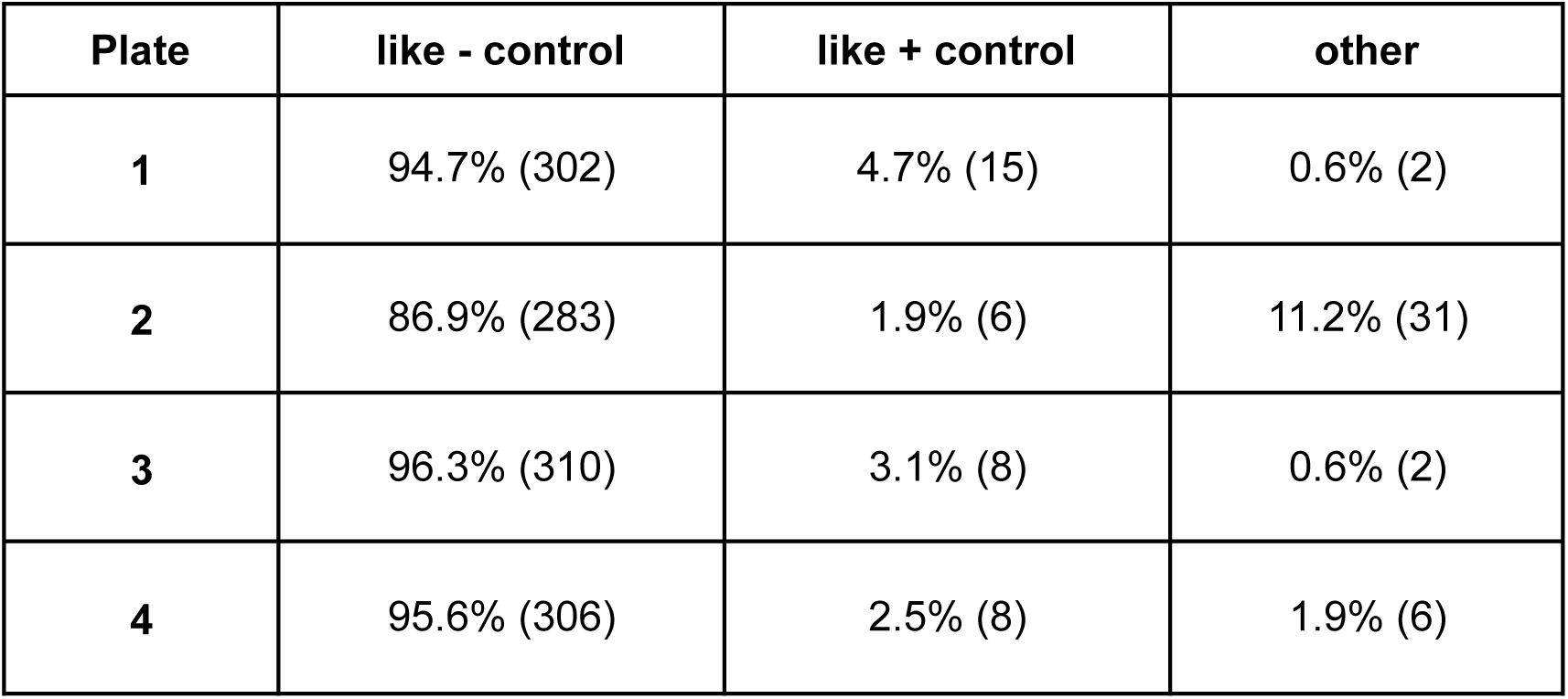
Cluster membership of controls and compound samples per plate in LOPAC-1280 library. In cases where different fields of view were assigned to multiple clusters, the label of the most frequently assigned cluster was used.

**Table 2:**
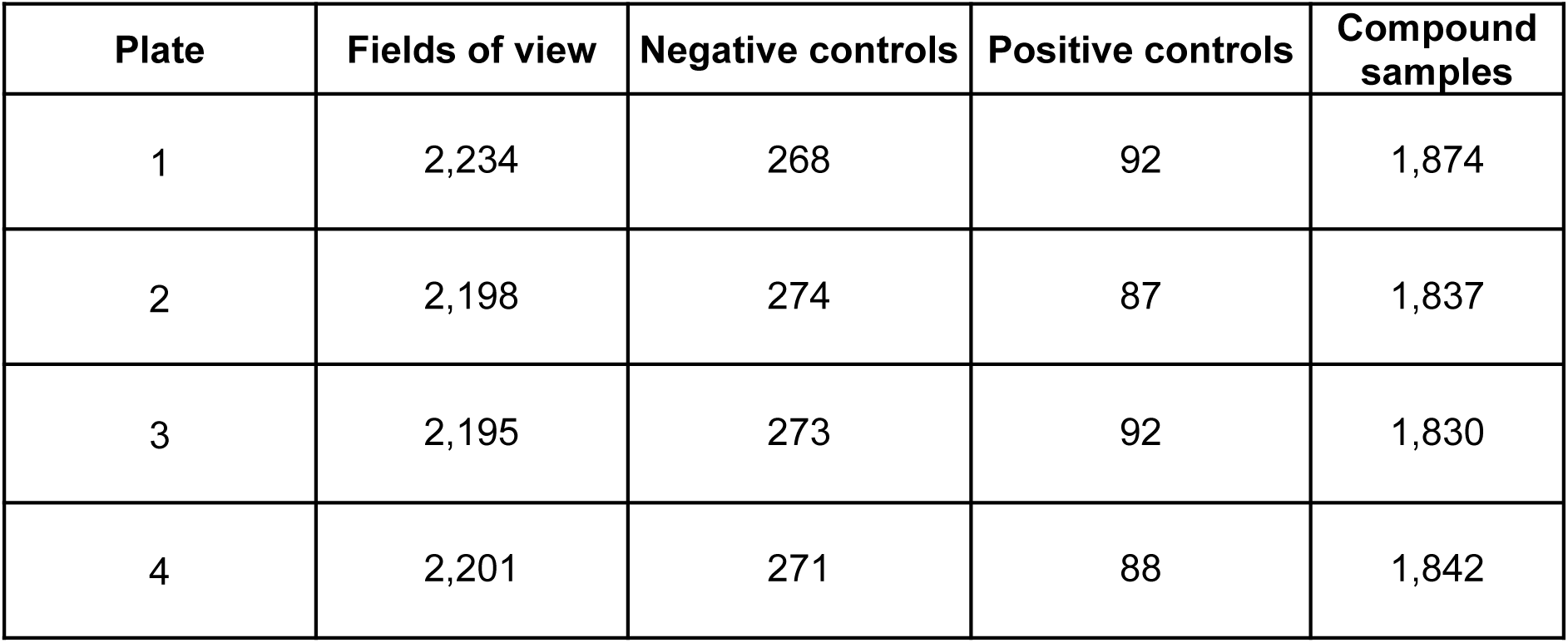
Image distribution according to experimental annotation from each plate of the LOPAC-1280 library.

| **Plate** | **Fields of view** | **Negative controls** | **Positive controls** | **Compound samples** |
|---|---|---|---|---|
| 1 | 2,234 | 268 | 92 | 1,874 |
| 2 | 2,198 | 274 | 87 | 1,837 |
| 3 | 2,195 | 273 | 92 | 1,830 |
| 4 | 2,201 | 271 | 88 | 1,842 |

When aggregated across all plates, the clustering assigned only 3.2% of compounds to the ‘other’ group and 2.9% to the ’like + control’ group, with both groups occupying contiguous regions of the feature space (Fig. 2C).

### 2.2 Integration of phenotypic and chemical feature space for supervised learning

Supervised learning methods have been widely adopted for building predictive models of compound activity, which in tandem with virtual screening can be effective tools for hit discovery and prioritization^34,35^. A common challenge in this approach is that such methods tend to identify hits that are structurally similar to those seen in training, partly because the training labels have been derived from prior molecular knowledge inclusive of structural priors. We reasoned that labelling compounds with their morphological endpoints could mitigate this challenge, on the basis that models would then learn associations between structural patterns and phenotypic outcomes rather than memorising structural similarity.

To examine the feasibility of this idea, we first studied the correlation between RDKit^36^ physicochemical descriptors and the morphological endpoints identified via the clustering analysis of CP features. We compared the normalised Euclidean distance from each compound to the negative control centroid in both CP and physicochemical descriptors (Fig. 3A). These results suggest that the morphological labels capture clear phenotypic differences among compounds, but these can be only weakly distinguished in the physicochemical space. In the CP space, we found statistically significant differences between the ‘like -’ and ‘like +’ groups, and the ‘like -’ and ‘other’ groups; differences between ‘like +’ and ‘other’ were not significant, likely because the latter aggregates compounds that can be similar to the positive controls. In the chemical descriptor space, the same groups were statistically similar, demonstrating that the morphological groupings are not driven by structural similarity between compounds. We performed a per-compound comparison of their distance to the negative control in both CP and physicochemical space (Fig. 3B), which revealed negligible correlation for the three groups (Spearman r ≤ 0.19 for all groups). Analysis of intra-group pairwise Tanimoto distances suggests that all three groups are chemically diverse (mean distance ≈ 0.9 for all groups, Fig. 3C). Taken together, these results confirm that the two representations capture independent aspects of compound action and that morphological labels do not correspond to structurally homogeneous clusters.

**Figure 3.**
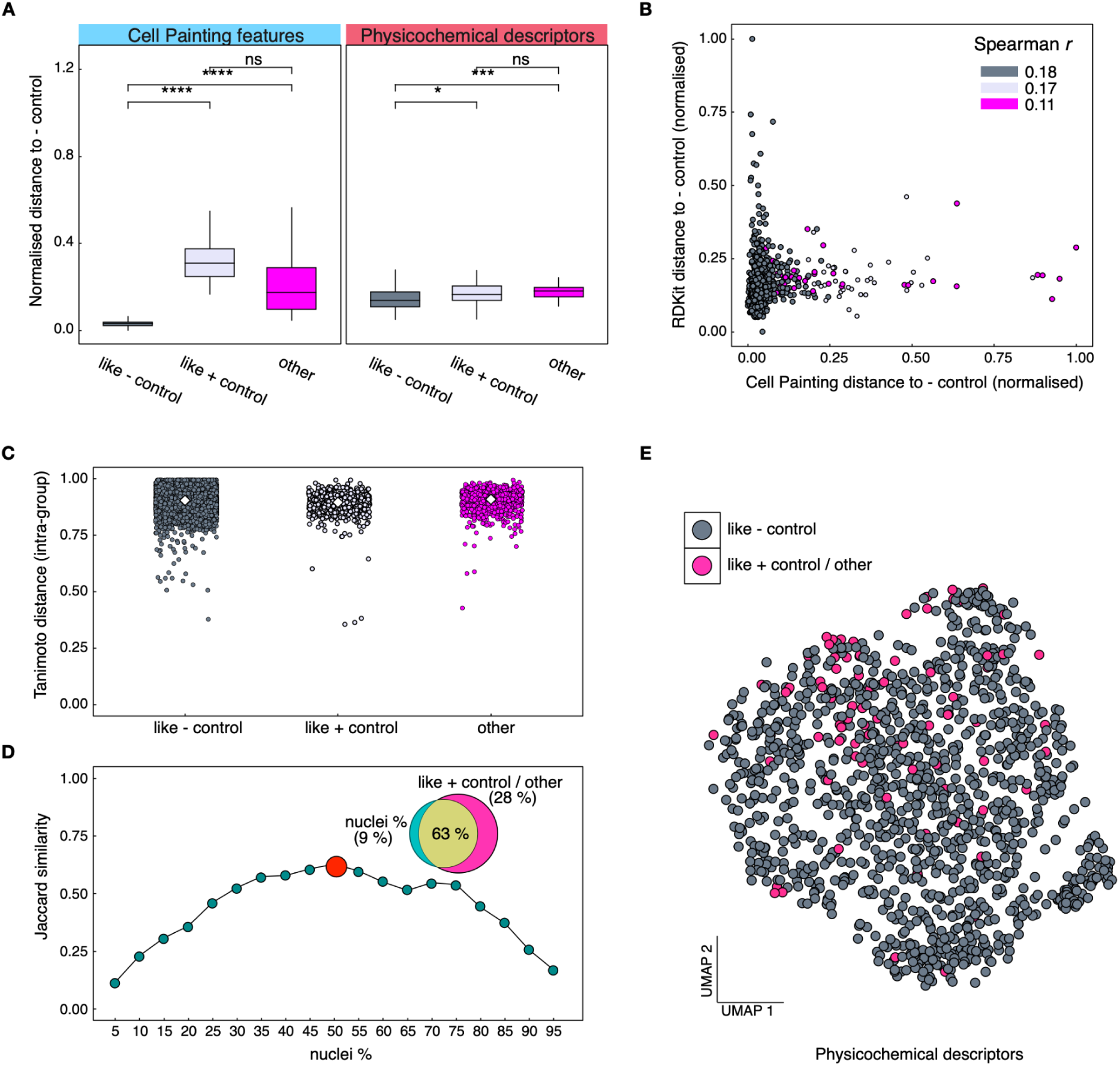
Integration of Cell Painting features and physicochemical descriptors for supervised learning. (**A**) Normalised Euclidean distance from each compound to the DMSO negative control centroid in Cell Painting (CP) feature space (left) and physicochemical descriptor space (right). The N= 1,276 compounds were grouped by the morphology-based cluster assignment from Fig. 2. Group-level separation was assessed by pairwise Welch t-tests; the groups are well separated in CP space (’like - control’ vs ’like + control’: Welch’s t = −13.6, p < 10^-16^; ‘like - control’ vs ‘other’: t = −5.6, p < 10^-6^) but only weakly distinguished in physicochemical space (’like - control’ vs ’like + control’: t = −2.4, p = 0.019; ‘like - control’ vs ‘other’: t = -3.96, p < 10^-3^). The ’like + control’ and ’other’ groups were not statistically different in either feature space (CP: p = 0.30; physicochemical: p = 0.49). (**B**) Normalised CP distance to the negative control against physicochemical distance to the negative control for each compound, coloured by cluster assignment. Per-compound correlation between the two distances was quantified by Spearman rank correlation, computed separately for each group. The absence of a strong correlation indicates that the two feature spaces capture independent signals. (**C**) Intra-cluster chemical diversity quantified by pairwise Tanimoto distance on Morgan fingerprints. Summary statistics show median ± IQR: the three groups show comparable diversity (median Tanimoto distance ≈ 0.90 ± 0.05), confirming that the morphological labels are not enriched for structurally homogeneous compounds. (**D**) Jaccard similarity between the set of 78 compounds aggregated from the ’like + control’ and ‘other’ clusters, and compounds whose nuclei count falls below a given percentage of the DMSO median. The maximum Jaccard similarity (0.63, nuclei count < 50%) is shown as a red dot and its distribution is depicted in the figure’s inset as an Euler diagram: 54 compounds appeared in both sets (63%), 24 exclusively in the ’like + control / other’ set (28%), and 8 exclusively in the nuclei count set (9%). (**E**) Labelled data for supervised binary classification, projected onto a two-dimensional UMAP space computed on the physicochemical descriptor space. Compounds from the LOPAC-1280 library were aggregated into two classes: ’like - control’ (1,198 compounds) and ’like + control / other’ (78 compounds).

To test if physicochemical descriptors and morphological labels could be integrated into a supervised machine learning model, we focussed on classification of compound activity as an evaluation task. We aggregated the three-cluster labelling (Table 1) into two classes for training, grouping the ’like + control’ and ’other’ clusters into a single class with N=78 compounds, with the remaining N=1,198 compounds assigned to a negative class. The rationale for this strategy is twofold: both ‘like +’ and ‘other’ clusters include compounds whose morphological profiles deviate from the untreated state, and the supervised learning task benefits from a positive class with sufficient samples for training. Moreover, the ’like + control’ and ’other’ groups were not significantly different in either feature space (Fig. 3A), which supports merging into a single class for training.

In phenotypic drug discovery, classification models of activity are typically trained on binary labels obtained from high-throughput readouts of cell viability such as nuclei counts^37–39^, which need to be thresholded into a binary readout. We compared the binary labelling and nuclei counts measured on our cell line^32^ via the Jaccard index (Fig. 3D). We observed low Jaccard indices across a sweep of nuclei count thresholds, confirming that our labels capture phenotypic information beyond cell viability alone. Even at the threshold that maximised the Jaccard index, there were 28% of morphologically labelled compounds that were above the corresponding nuclei count threshold (Fig. 3D, inset). The UMAP projection of the binary dataset featurised with physicochemical descriptors displayed a broad distribution of the positive class (Fig. 3E), which is beneficial for training models with limited data^40,41^.

### 2.3 Supervised learning for compound screening

To train binary classifiers, we reshaped the data to overcome the marked class imbalance (6.1%, 78 positives vs 1,198 negatives) via two complementary strategies: rebalancing the training set by undersampling the majority class, and reducing the feature space to avoid overfitting. We transformed the physicochemical descriptors into PC space and computed pairwise Euclidean distances between both classes. Using a *k*-nearest neighbours approach, for each positive compound we defined a neighbourhood of increasing radius, progressively incorporating members of the negative class. This produced *k* = 1 to *k* = 1,198 separate training sets of increasing size. We determined the number of PCs required to explain 90% of the variance in each training set (Fig. 4A), so as to balance two competing objectives: a low *p*/*n* ratio, where *p* is the number of features for training and *n* is the total number of training compounds (78 positives plus the *k* selected negatives, Fig. 4A red curve), and a balanced class distribution (Fig. 4A, blue curve). Both curves plateau rapidly after *k* ≈ 100 neighbours, indicating diminishing returns from including negative compounds within a larger radius.

**Figure 4.**
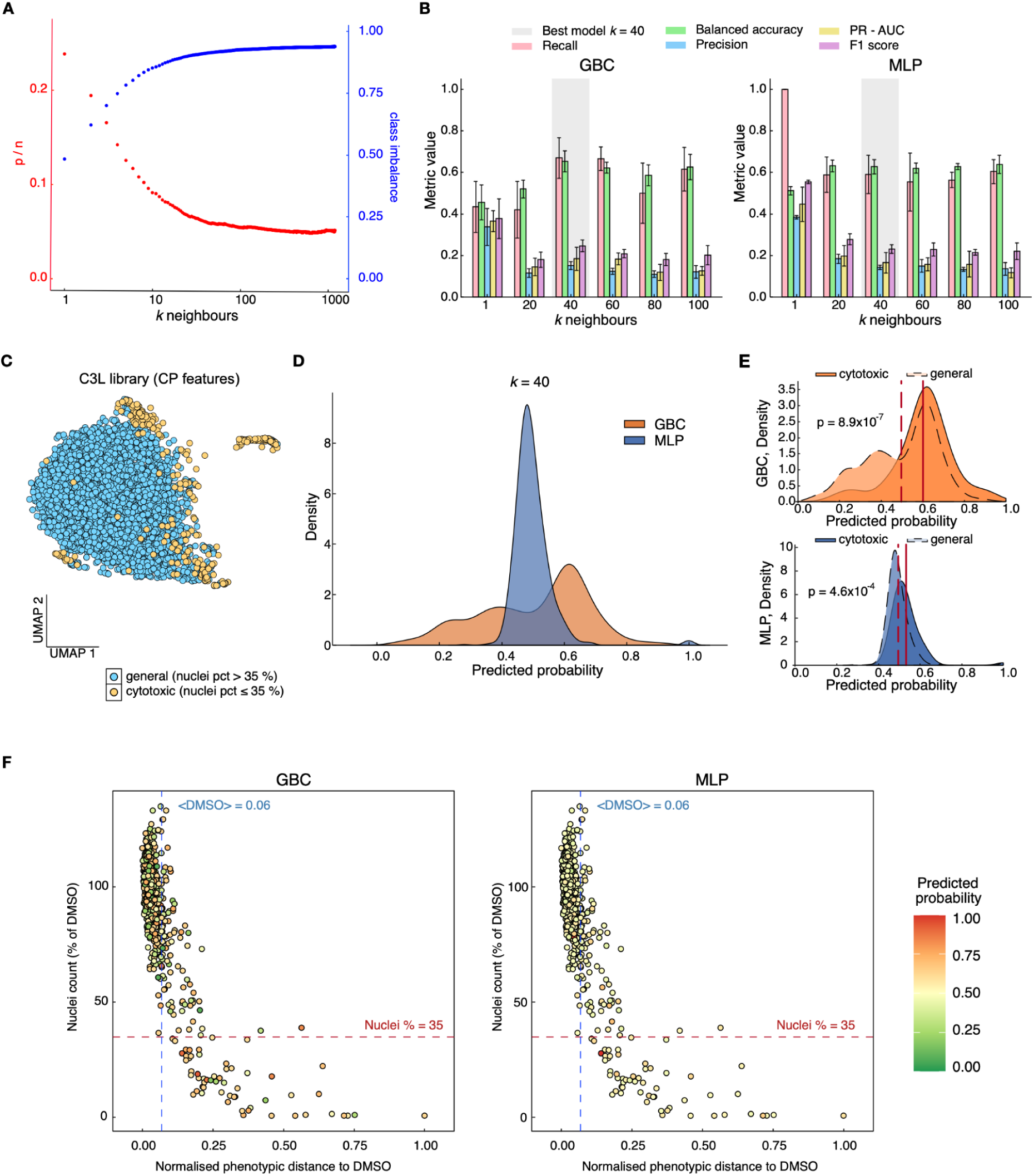
Supervised learning for GBM experimental screening. (**A**) Rebalancing of training data based on *k*-nearest neighbours in physicochemical descriptor space. For each positive compound, we retained its closest *k* negatives based on the Euclidean distance between Principal Components (PC) computed from physicochemical descriptors. Shown are the class imbalance (fraction of negative over total samples) and the *p*/*n* ratio defined as the number of PCs needed to explain 90% of the variance normalized by the total number of training samples. (**B**) Classification performance in cross-validation for gradient boosting classifier (GBC) and multilayer perceptron (MLP) trained on the selected PCs for varying levels of class rebalancing. Error bars denote mean ± standard deviation across four cross-validation folds. We chose *k* = 40 neighbours as the optimal level of rebalancing for both models based on balanced accuracy (GBC: 0.65 ± 0.05; MLP: 0.62 ± 0.03). (**C**) Two-dimensional UMAP projection of the C3L library (775 compounds) in Cell Painting feature space, coloured by nuclei count relative to the DMSO negative control (threshold ≤ 35%). (**D**) Prediction scores of the GBC and MLP classifier applied to the C3L library. Of the original features in PC space we retained 36, to match the dimensionality used during model training at *k* = 40. (**E**) Prediction scores for the C3L library stratified by nuclei count (’cytotoxic’: nuclei count < 35% of the DMSO mean, n = 59; ’general’: remaining compounds, n = 716); p-values from a Welch’s t-test between both distributions were computed. (**F**) Scatter plot of the C3L virtual screen phenotypic distance from the negative controls, nuclei count (cytotoxicity), and classification score. The top-right quadrant contains compounds that induce morphological change without overt cytotoxicity.

We selected six of these training sets at *k* = 1, 20, 40, 60, 80, and 100 and trained two models from different families on each: a gradient boosting classifier (GBC) and a multilayer perceptron (MLP), selected for their different inductive biases and potential for performance gains under hyperparameter optimisation. We used Optuna^42^ with four cross-validation folds to optimize hyperparameters independently at each *k* value, using the PCs retaining 90% of the variance as training features. We evaluated five metrics across all twelve model and dataset combinations (Fig. 4B) and selected *k* = 40 as the best performing case for both models based on balanced accuracy (GBC: 0.65 ± 0.05; MLP: 0.62 ± 0.03). These models were carried forward for virtual screening and further analysis.

We performed a virtual screen on the C3L collection^25^, which comprises 789 compounds. Of these, 775 were available on the 3 μM imaging plates and were screened using both the GBC and MLP models at *k* = 40. We selected the C3L library so as to compare with independently generated Cell Painting data for the same cell line^32^, and thus evaluate model predictions against both morphological and cytotoxicity readouts (Fig. 4C). Each model was trained on the full *k* = 40 dataset using the optimal hyperparameters identified in cross-validation and retaining 36 PCs, to match the dimensionality used during model training at this *k* value. The predicted probability distribution of the GBC model was right-skewed and covered the whole prediction range, whereas the MLP distribution was bimodal, peaking first at a lower probability than GBC and with a small cohort of high probability compounds (Fig. 4D).

Given that the training compounds were labelled according to morphological endpoints, we sought to determine if the models were simply recapitulating cytotoxicity, i.e. whether compounds with low nuclei counts were systematically assigned higher predicted probabilities. We separated the C3L library into two cohorts: 59 ‘cytotoxic’ compounds with nuclei counts below 35% of the DMSO negative control value, and the remaining 716 ‘general’ compounds, and compared their predicted probability distributions using a Welch’s t-test (Fig. 4E). In both models, the cytotoxic group of C3L compounds received modestly higher mean probabilities than the general group (GBC: 0.60 vs 0.50, t = 5.37, p < 10⁻⁶; MLP: 0.53 vs 0.50, t = 3.69, p < 10⁻³). This is expected, since compounds that kill cells necessarily alter morphology, and the morphological labels capture this signal. Critically, however, the differences are modest and the mean probability of the general cohort remains around 0.50 in both models, indicating that many non-cytotoxic compounds also received predicted probabilities above 50%. This suggests that the trained models are not merely identifying cytotoxic compounds but are capturing a broader set of morphological perturbations.

To further demonstrate the utility of our approach, we projected the results of the virtual screen across nuclei counts, phenotypic distance to the centroid of the DMSO negative control, and predicted probability by both classification models (Fig. 4F). We observed that both models ascribe non-negligible scores to compounds with high nuclei count and large phenotypic distance, which are those most mechanistically informative candidates: compounds that induce substantial morphological change without cytotoxic effects. It is within this quadrant that the morphology-informed labelling is most valuable, enabling the model to distinguish promising candidates from the bulk of inactive compounds. Compounds associated with low nuclei count and large phenotypic distance are cytotoxic and induce substantial changes in morphology, but the latter are likely confounded by cell death, making it difficult to attribute the morphological signal to a specific mechanism of action rather than to a general cytotoxic response.

## 3 Discussion

In this work, we presented a computational strategy for integrating morphological profiling data with chemical structure information into supervised learning models. By labelling compounds according to their phenotypic effect and training classifiers on physicochemical descriptors, our approach bridges two complementary sources of information into a single predictive model for virtual screening. Our results on the LOPAC-1280 screen of a patient-derived mesenchymal GBM stem cell line suggest that morphology-derived labels are only weakly predictable from chemical structure, which highlights the benefits of unbiased analyses of phenotypic end points without pre-supposing a specific mechanism of action. When applying the trained models to an independent screen on a different compound library (C3L), prediction scores were only slightly higher for cytotoxic compounds, and many non-cytotoxic compounds with large phenotypic change received high scores (Fig. 4). Together, these results suggest that our approach teases out largely distinct information encoded in structure and cell morphology. For virtual screens, this approach can help identify structurally diverse hits with predicted activity grounded on phenotypic evidence rather than chemical similarity to the training set^38^.

Previous related work has compared the two approaches present here (CP features vs physicochemical ones) to measure their performance when deployed for training ML models separately^43–45^ and together^46–48^. Other drug discovery high-throughput screens have used CP features directly for training ML models^49^. In comparison, our application follows a sequential approach: it labels compounds directly from their CP profiles, then trains models on physicochemical descriptors.

Our approach is particularly promising for complex assays, associated with high cost of high-throughput imaging. Thus while the Cell Painting assay is readily scalable when using established cell lines^50^, its application to more disease relevant models can be restricted by biological complexity and high costs. In the case of the patient-derived GBM stem cell models employed in this paper, while these are suitable for expansion *in vitro* and high-throughput screening, scaling to larger diverse chemical library screens is limited by the slow doubling time and cost of defined media supplements and the extracellular matrix^51^. Our strategy of training models on physicochemical descriptors was deliberately chosen to make the virtual screening stage accessible and cost-effective. Users who wish to screen novel compound libraries need only provide SMILES representations, without generating additional Cell Painting data. The integration of Cell Painting data with machine learning models for virtual screening has the potential to accelerate the application of Cell Painting and other phenotypic drug discovery strategies to more complex and disease relevant *in vitro* models including rapidly emerging New Approach Methodologies (NAMs).

Because the clustering is unbiased, we do not know in advance how many clusters are appropriate for downstream training. We opted for a binary classification approach, which sacrifices the granularity of the phenotypic endpoints seen in training. Other campaigns could anchor the clustering around compounds with known mechanisms of action, or use high quality target-annotated libraries in the Cell Painting screen for training, to identify more than two phenotypic clusters. However, each additional cluster leaves fewer samples per label, which increases the risk of overfitting. Class imbalance compounds this problem in multi-label classification, because rare labels are heavily outnumbered by the dominant negative class. Common solutions include oversampling rare classes, undersampling the majority class, applying class-weighted loss functions, or generating synthetic samples^52–54^. In this study, we addressed imbalance by selecting the negative compounds nearest to each positive compound in physicochemical space, which improved the balance of the training compounds without discarding most of the data. Extending such strategies to multi-label settings could support finer-grained classification without requiring large numbers of per-class examples.

Our work offers a way for experimentalists to inform compound panel design. While we have demonstrated the strategy here on a GBM stem cell line representing the mesenchymal transcriptomic subtype of this disease, the pipeline can be adapted to Cell Painting screens performed across other cell models. Future work should test whether the approach generalises to other disease-relevant models and compound libraries. Such studies would clarify how much of the predictive signal reflects biological phenotype rather than chemistry. Ultimately, combining morphological and structural information may help expand the chemical space of phenotypic profiling across complex *in vitro* model systems to better inform which compounds to prioritise for subsequent mechanistic characterization and medicinal chemistry programs.

## 4 Methods

### Software

Data processing and machine learning analyses were performed in Python 3.12.7, using scikit-learn 1.9.0 (clustering, PCA, classification models, preprocessing), RDKit 2025.03.6 (physicochemical descriptors, Morgan fingerprints, Tanimoto similarity), Optuna 4.4.0 (hyperparameter optimisation), umap-learn 0.5.11 (UMAP projections in Python), and SciPy 1.17.1 (statistical tests). Plotting was performed in R 4.5.0 using packages ggplot2 3.5.2, ggpubr 1.0.0 (statistical visualisations), and dplyr 1.2.1 (data manipulation). Image-based feature extraction was performed using CellProfiler 3.1.5 [22]. All UMAP projections used hyperparameters n_neighbors=50, min_dist=0.1, and spread=1.

Statistical comparisons of group means were performed using the Welch’s t-test with unequal population variances:

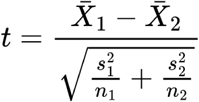

with degrees of freedom approximated by the Welch’s-Satterthwaite equation:

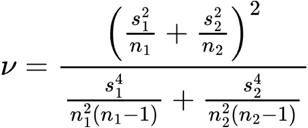

where *X̄_i_* is the sample mean, *s_i_*^2^ the sample variance, and *n_i_* the sample size of group *i*. It was computed via ttest_ind() from Python’s scipy.stats module with equal_var=False.

### Dimensionality reduction of cell painting data

#### Cell painting dataset

We employed CP data from the LOPAC-1280 library applied to the GCGR-E21 cell line, published in our earlier work^32^. Compounds were distributed across four 384-well plates with up to six fields of view per well:

The library contained 1,276 unique compounds. For each plate, 1,154 phenotypic features were calculated using CellProfiler. Each file contained 10 metadata columns: Barcode, Well, Conc.nM, Annotation, Library, Compound.ID, SMILES, Site, Cell_line, and Count_Nuclei. The positive control used was paclitaxel at 1 μM and the negative control was DMSO at 0.1% (v/v). Each plate was analysed individually for the unsupervised learning task; for supervised learning via binary classification all the compound samples were assembled together to form one unique training dataset.

Data cleaning and preprocessing was performed in Python, independently for each plate. After removal of CP features with constant or undefined values, the data were z-score standardised to zero mean and unit variance using StandardScaler(). To reduce multicollinearity, from pairwise Pearson correlation coefficients we further removed one feature from each pair exceeding |r| > 0.90. After cleaning, the number of CP features retained per plate were 531 (Plate 1), 533 (Plate 2), 551 (Plate 3), and 579 (Plate 4).

#### Physicochemical descriptors

Descriptors were computed from SMILES representations using the MolecularDescriptorCalculator class from the RDKit library. We initially generated 217 descriptors per compound, which were reduced to 192 after removing constant-value columns and features containing undefined values. The resulting feature matrix provided a unique, structure-based representation for each of the 1,276 compounds. Intra-cluster structural diversity was assessed using Morgan circular fingerprints (radius=2, nBits=2,048) with pairwise Tanimoto distances computed within each morphological group. Euclidean distances to the DMSO negative control centroid were computed in both Cell Painting and physicochemical descriptor spaces after joint z-score standardisation and min-max normalisation to [0, 1]. The Jaccard index was used to quantify the overlap between morphology-based and nuclei-count-based compound classifications across a range of thresholds (5–95% of the DMSO median nuclei count).

### Supervised learning via binary classification

#### Data resampling for model training

To address the severe 6.1% class imbalance, we employed a *k*-nearest neighbours resampling strategy in PC space. Physicochemical descriptors were z-score standardised and Euclidean distances were computed from each positive compound to every negative compound in full PC space using cdist() from scipy.spatial.distance. For each positive compound we defined a neighbourhood of increasing radius, progressively incorporating members of the negative class. This produced training sets of increasing size from *k* = 1 to *k* = 1,198; for each, PCA was refit and the number of PCs explaining 90% of variance was recorded. The *p/n* ratio (PCs divided by dataset size) and class balance (fraction of negatives) were tracked across *k* values to inform the choice of training set (Fig. 4A).

#### Model training

We trained 12 binary classifiers using six training datasets with *k* = (1, 20, 40, 60, 80, and 100) and two architectures: a gradient boosting classifier (GBC) via function GradientBoostingClassifier() from the ensemble module of Python’s library scikit-learn and a multilayer perceptron (MLP) via function MLPClassifier() from the neural_network module, also of scikit-learn. In both cases the PCs underwent normalisation between 0 and 1 using the MinMaxScaler() function from the package preprocessing of the library scikit-learn. In each case we used the Optuna framework to tune the parameters:

| **Model** | **Parameter** | **Range** |
|---|---|---|
| GBC | max_depth | (1 - 10) |
|  | min_samples_split | (2 - 10) |
|  | min_samples_leaf | (1 - 10) |
|  | n_estimators | (50-600) |
|  | learning_rate | (0.01 - 1.0, log) |
|  | subsample | (0.1 - 1.0) |
| MLP | n_layers | (1 - 3) |
|  | n_units | (8 - 160) |

Each of the 12 models ran 300 trials and four cross-validation folds. Optuna used the metric recall for hyperparameter selection. Each model implemented a different strategy to handle class imbalance. GBC used inverse frequency sample weighting via the parameter sample_weight, with the weight of each training class computed as

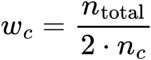

where *n*_total_ is the total number of compounds in the dataset and *n_c_* is the number of compounds in class *c*. MLP used oversampling during training, which consisted of duplicating the minority class until balancing it via the parameter oversample in the intermediary Optuna function _cv_objective().

#### Model evaluation

During evaluation after tuning the final model with Optuna, GBC used calibration via the wrapper CalibratedClassifierCV() from the module calibration of the scikit-learn library to smooth GBC’s bimodal classification output. The calibration parameters were method ‘isotonic’ and cv = 4. MLP was evaluated without oversampling of the minority class. We computed five metrics with four fold cross-validation: recall, balanced accuracy, precision, F1-score and precision-recall area under the curve:

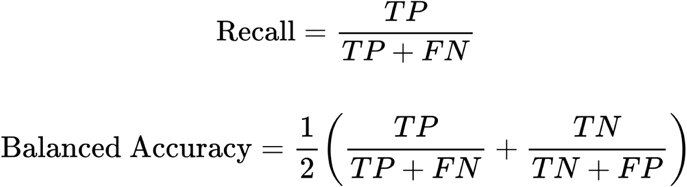

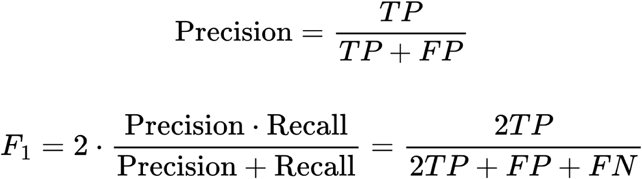

We used balanced accuracy for selecting the best model due to the general imbalanced classification of the classes (Fig. 4B).

#### Prediction library

For virtual screening, we used the Comprehensive anti-Cancer small Compound Library (C3L) of 775 compounds^25^, distributed across three 384-well plates. Cell Painting data were independently available for this library, enabling evaluation of model predictions against both morphological and cytotoxicity readouts. To correct for plate-level batch effects, each Cell Painting feature was normalised per plate by subtracting the median and dividing by the median absolute deviation (MAD) of the DMSO negative controls on that plate. Features with MAD equal to zero on any plate were excluded from subsequent analysis. Nuclei counts were normalised as a percentage of the per-plate DMSO median. After normalisation, DMSO controls were excluded and the sample compounds were processed through the same morphological profiling pipeline as the training data: quality filtering, z-score standardisation, decorrelation at |r| > 0.90, and two-dimensional UMAP projection (Fig. 4C). The UMAP embedding was coloured by binarised nuclei count (≤ 35% of DMSO median vs > 35%) to visualise the relationship between cytotoxicity and morphological structure in the prediction library. To confirm that the batch correction was effective, the UMAP embedding was also inspected by plate identity, which showed no visible plate-level clustering.

#### Virtual screening

We screened the C3L library using the GBC and MLP models at *k* = 40. Each model was trained on the full *k* = 40 dataset using the optimal hyperparameters identified during cross-validation. We calculated the compounds’ physicochemical descriptors and transformed them into PC space. We retained 36 PCs, matching the dimensionality used during model training at *k* = 40. To predict the probabilities we employed the function predict_proba() from the scikit-learn library. In the case of GBC we employed the wrapper CalibratedClassifierCV() in the same mode as described in the Model evaluation section above. MLP probabilities were obtained directly from predict_proba() without additional calibration.

#### Author contributions

1. V. S. B designed the computational modelling approach, curated datasets, created data visualisations, performed and evaluated virtual screen; R. J. R. E. and J. C. D. performed compound screening and data analyses ; N. O. C and D. A. O designed and supervised the research. All authors wrote the original draft.

## Acknowledgements

This work was supported by a Rosetrees Interdisciplinary Award (ID2022/100030) to NOC and DAO and a joint Cancer Research UK (C42454/A28596) and The Brain Tumour Charity award (GN-000676). NOC also acknowledges support from The Scottish Brain Tumour Research Centre of Excellence award. We thank Gillian Morrison and Steven Pollard from the Cancer Research UK Glioma Cellular Genetics Resource for provision of patient-derived GBM stem cell lines.

## Supplementary Materials

## Supplementary Materials

**Supplementary Figure 1.**
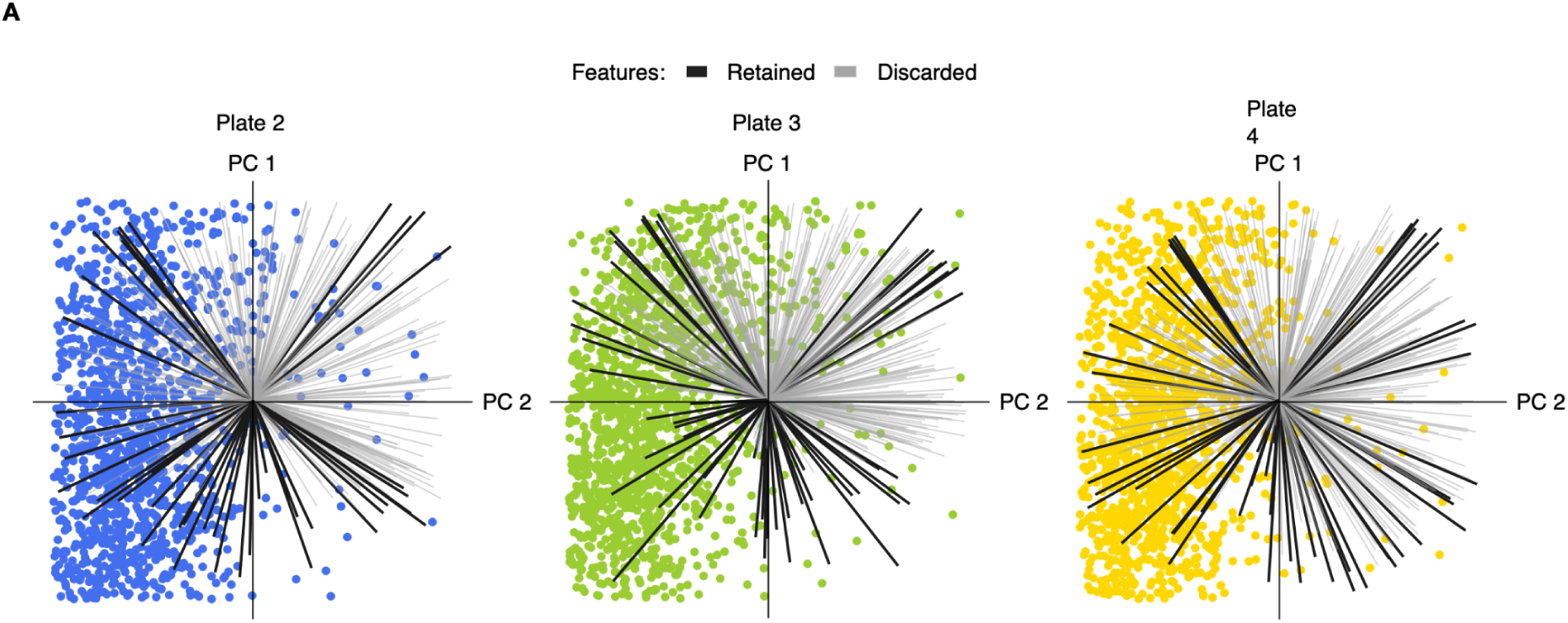
F**e**ature **selection by angular slice in PC space for plates 2-4 of the LOPAC-1280 library.** Biplots of the first two principal components were computed; vectors represent each feature’s correlation with PCs 1 and 2. The PC space was divided into 12 equiangular angular segments, and the seven features with the highest loading magnitude were retained from each segment (black vectors), reducing the feature space to 84 features per plate. Grey vectors denote discarded features.

**Supplementary Figure 2.**
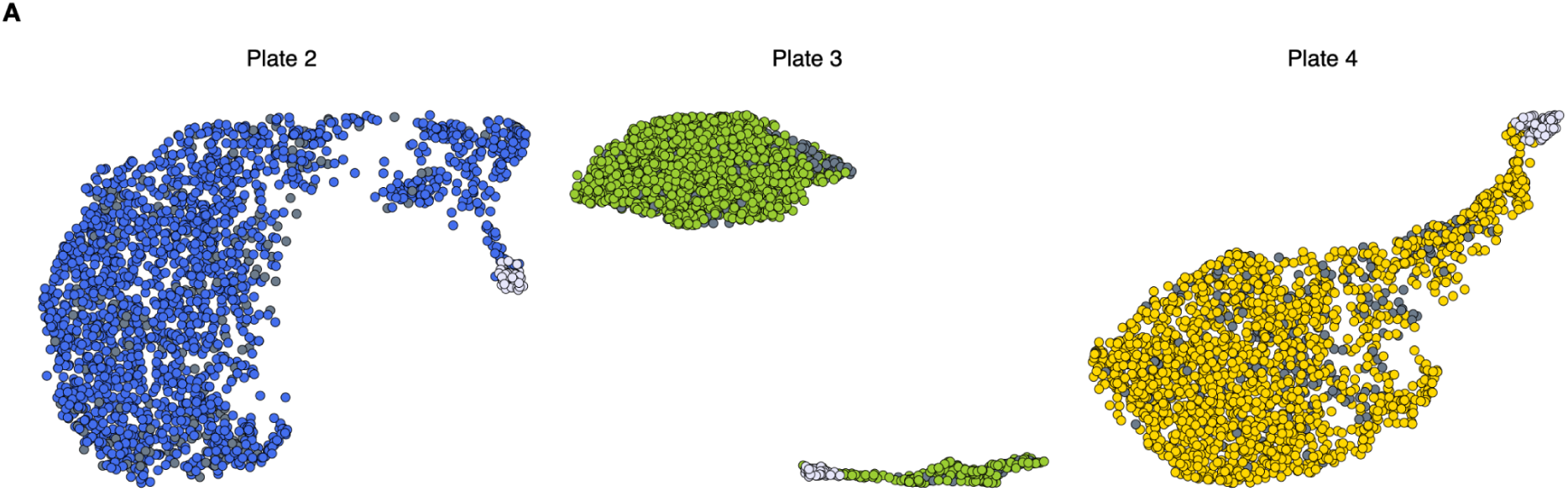
T**w**o**-dimensional UMAP projection of Plates 2-4 in the reduced PC space.** These are equivalent plate figures to Fig. 1C for plate 1 and were built with the 84 retained features described in Supplementary Figure 1.

